# Annotating DNA variants on haplotypes

**DOI:** 10.64898/2026.12.12.773600

**Authors:** Yuefan Huang, Wen Huang

## Abstract

Annotation of DNA variants is a critical step following variant identification through whole genome sequencing. However, existing tools do not fully accommodate variants on the same haplotypes, which is problematic for identification of loss-of-function (LoF) alleles. We developed a haplotype-based variant annotation framework, called Block Resolution and Annotation of Integrated DNA (BRAID), that integrates all variants on the same haplotypes. BRAID demonstrated superior accuracy and more comprehensive features than existing tools when evaluated on a synthetic test dataset. We applied BRAID to whole genome variant datasets in humans, flies, and cattle and found widespread compensatory effects, an enrichment of low frequency LoF alleles, and tolerance to LoF in large gene families such as olfactory receptors across all three species. Application of BRAID to bulls with subfertility identified potential candidate LoF genes that may have contributed to the phenotype. Our results demonstrated the versatility and utility of BRAID in functional annotation, establishing it as a scalable framework for human genetics, agricultural breeding programs, and evolutionary genomics.

## Background

Advances in high throughput short-read sequencing technologies have facilitated the production of whole genome and exome sequences for a large number of individuals in many species, including human (Karczewski et al. 2020), livestock animals such as cattle (Daetwyler et al. 2014), pig (Ding et al. 2023) and chicken (Zhu et al. 2025), and model organisms including yeast (Peter et al. 2018), fly (Mackay et al. 2012), and mouse (Keane et al. 2011). These collections of DNA sequences allow the identification of millions of small DNA variants and characterization of genetic diversity, significantly improving our ability to map disease risk and quantitative trait loci, and perform genetic prediction. More recent development in long-read sequencing technologies has led to the assembly of many haplotype-resolved and nearly gapless and telomere to telomere (T2T) genomes, paving the way to fully characterize genome variation (Nurk et al. 2022; Liao et al. 2023; Kalbfleisch et al. 2024).

However, predicting the functional impact of mutations and DNA variants remains a challenging problem. Existing widely used methods such as the VEP (McLaren et al. 2016), SnpEff (Cingolani et al. 2012) and ANNOVAR (Wang et al. 2010) treat variants as independent units and annotate them separately, yet alleles inherited on the same haplotypes affect polypeptide sequences combinatorially. For example, a missense variant predicted to be deleterious may be compensated by a second variant in the same codon. Another example is multiple nearby frameshift mutations collectively keeping translation in frame without drastically changing the polypeptide sequences (MacArthur et al. 2012). Therefore, it is important to annotate variants in the context of all alleles inherited on the same haplotypes. In particularly, annotation of loss-of-function (LoF) effects requires integrative annotation as compensatory mutations often restore functions of proteins (MacArthur et al. 2012).

Recent development in variant annotation tools has begun to take account of haplotype phasing information or multiple variants simultaneously. For example, LOFTEE used by the gnomAD database primarily relies on filtering putative LoF mutations where nearby variants may rescue the LoF effects (Karczewski et al. 2020). The Haplosaurus module in the Ensembl VEP suite takes into account haplotype phasing information but ignores variants located in intronic regions or variants spanning CDS boundaries including splice site variants (Spooner et al. 2018). The ProHap database uses haplotype information to integrate multiple variants but is specifically focused on constructing a protein variant database from haplotype reference panels rather than annotating DNA variants (Vašíček et al. 2025).

Here we introduce a new software tool called Block Resolution and Annotation of Integrated DNA (BRAID) to overcome these challenges. BRAID is capable of integratively annotating all DNA variants on the same haplotypes and correctly resolving splice variants and compensatory effects, improving accuracy of variant effect prediction.

## Results

### BRAID algorithm and workflow

BRAID implements a four-step workflow for block resolution and annotation of integrated DNA (Figure 1). In the first step, BRAID extracts exon and CDS boundaries from the reference annotation and DNA sequence from the reference genome sequence for each gene. Secondly, BRAID reads the phased VCF file, groups them into gene blocks, and finds variants that overlap with splice sites and CDS from each haplotype.

**Figure 1.**
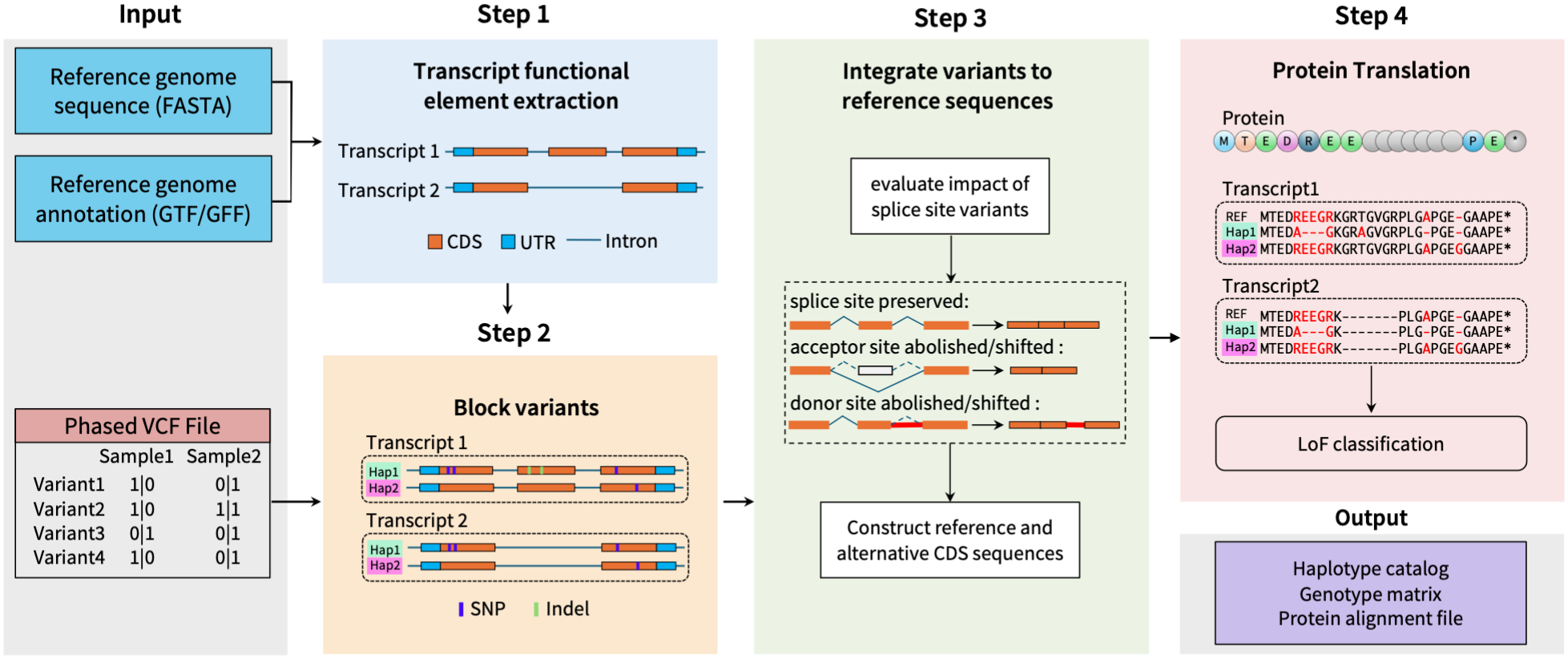
Overview of the BRAID workflow. BRAID takes reference genome, reference transcriptome, and phased genotype files, annotates variants on haplotypes, and outputs haplotype catalog, genotype matrix, and protein alignments.

Subsequently, BRAID evaluates the impact of splice site variants, splices coding exons, and replaces reference sequence with variant alleles. Finally, reference and alternative coding haplotypes are translated and aligned. Protein sequence identity between alternative and reference haplotype is estimated for each protein coding transcript. We consider a haplotype LoF if the protein sequence identity with the reference is below a threshold (80% by default) for all transcripts within the gene. BRAID generates three outputs, a haplotype catalog, a genotype matrix, and an alignment file containing all alignments of protein sequences between alternative and reference haplotypes.

### Evaluation of tool performance

To evaluate the performance of BRAID and other state-of-the-art DNA variant annotation tools including SnpEff (Cingolani et al. 2012) and VEP-Haplosaurus (Spooner et al. 2018), we developed a synthetic test dataset with known sequences, gene annotations and variants, and compared the features and performance of variant annotation for the three tools. We considered a wide range of variant classes, including single nucleotide variants that caused missense changes, start codon loss, stop codon gain, and splice site variants as well as indels that led to frameshift changes, focusing on challenging cases (Figure 2). All of BRAID, SnpEff, and VEP-Haplosaurus were able to correctly annotate single variants independently (Figure 2, cases 1 and 2). However, only BRAID and VEP-Haplosaurus annotated the combined effects of two or more variants on the same haplotypes (Figure 2, cases 3-5). For example, SnpEff annotated two nearby indels as two independent frameshift mutations. When placed on the same haplotype, the downstream frameshift insertion restored the reading frame shifted by the upstream frameshift deletion (Figure 2, case 3), which were correctly identified by both BRAID and VEP-Haplosaurus. However, a significant limitation of VEP-Haplosaurus is its inability to annotate splice site variants. BRAID is able to not only annotate splice variants but also integratively consider combined effects of multiple variants that are at or near splice sites (Figure 2, case 6-12). In summary, BRAID overcomes known limitations of existing variant annotation tools on challenging cases such as combined effects of multiple variants and splice site variants, providing a more comprehensive solution to the variant annotation problem.

**Figure 2.**
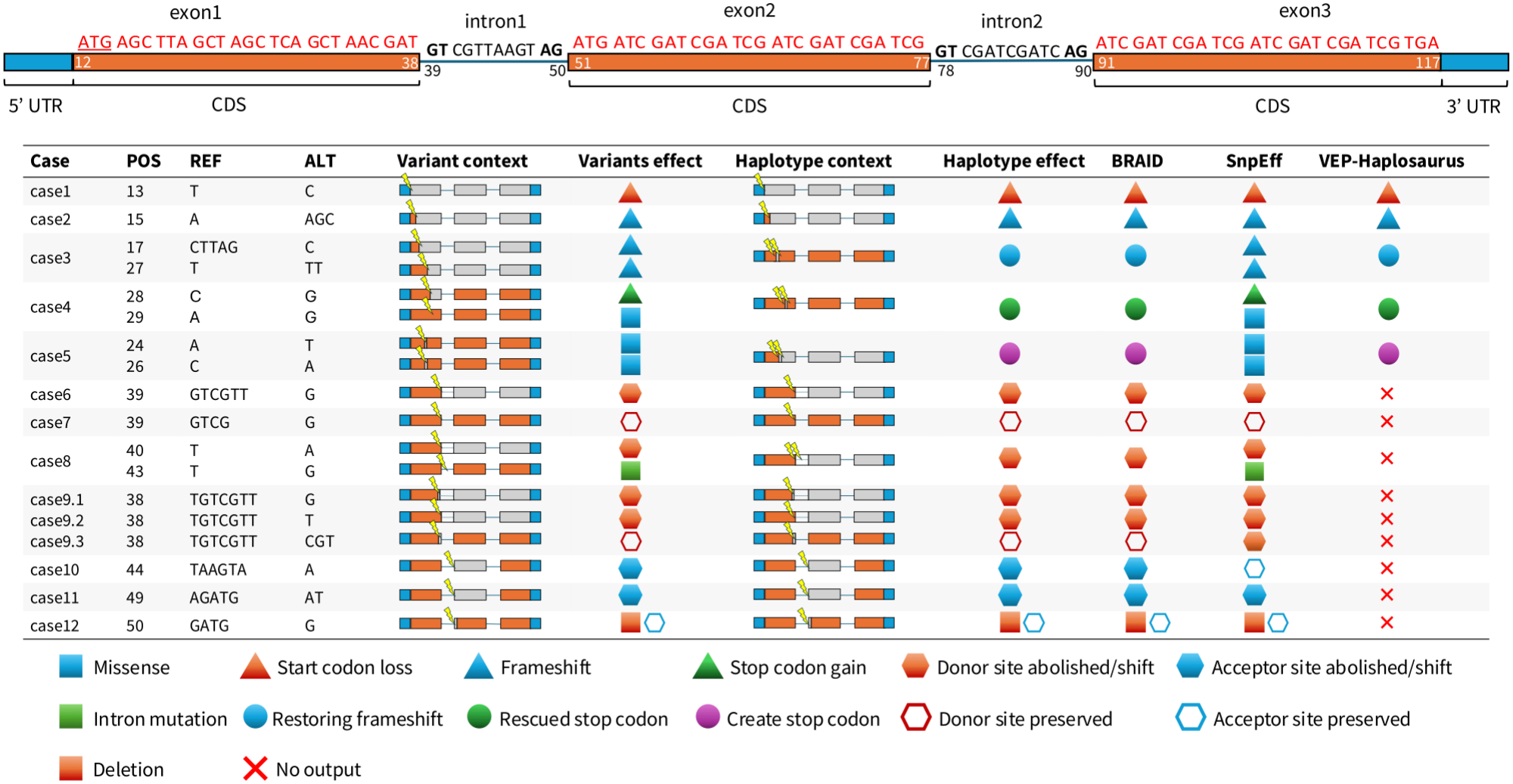
Annotation of a synthetic dataset. Sequences are shown on top of the gene model with landmark positions indicated. The synthetic dataset included the reference sequence, reference annotation, and phased variant genotypes. Anticipated true effects (variant and haplotype) and those output by the three annotation tools are listed.

### Landscape of compensatory variation

To demonstrate its utility in population scale whole genome sequences, we applied BRAID to publicly available whole genome sequencing datasets in three species, including human, cattle, and fly. The three datasets differed significantly in their sequencing depths, variant calling procedures, and demographic histories. The human dataset was from a phased reference panel including 4,091 individuals from the HGDP and 1000 Genomes projects (Koenig et al. 2024). The cattle dataset was from the 1000 Bull Genomes project (Daetwyler et al. 2014) and contained 4,109 bulls from various *Bos taurus* breeds. The fly dataset was from the *Drosophila melanogaster* Genetic Reference Panel (DGRP) and contained 205 fully sequenced inbred strained (Huang et al. 2014).

A key advantage of BRAID is its ability to annotate multiple variants integratively. This is especially critical in the presence of compensatory variation, where one DNA variant compensates for the effect of another. We considered two categories of compensatory variation and investigated their prevalence in the three datasets. First, we considered compensatory frameshifts where multiple frameshift indels combinatorically restore reading frames (Figure 3). The median number of genes harboring compensatory frameshifts was 13 in each human individual, 248 in each bull, and 156 in each fly inbred line. Notably, there were significantly higher numbers of genes having compensatory frameshifts in cattle and fly, which may reflect the unique demographic histories for these two populations. The cattle breeds included in the dataset were intensively selected for economic traits. The fly population was an inbred panel with lines going through extreme population bottlenecks.

**Figure 3.**
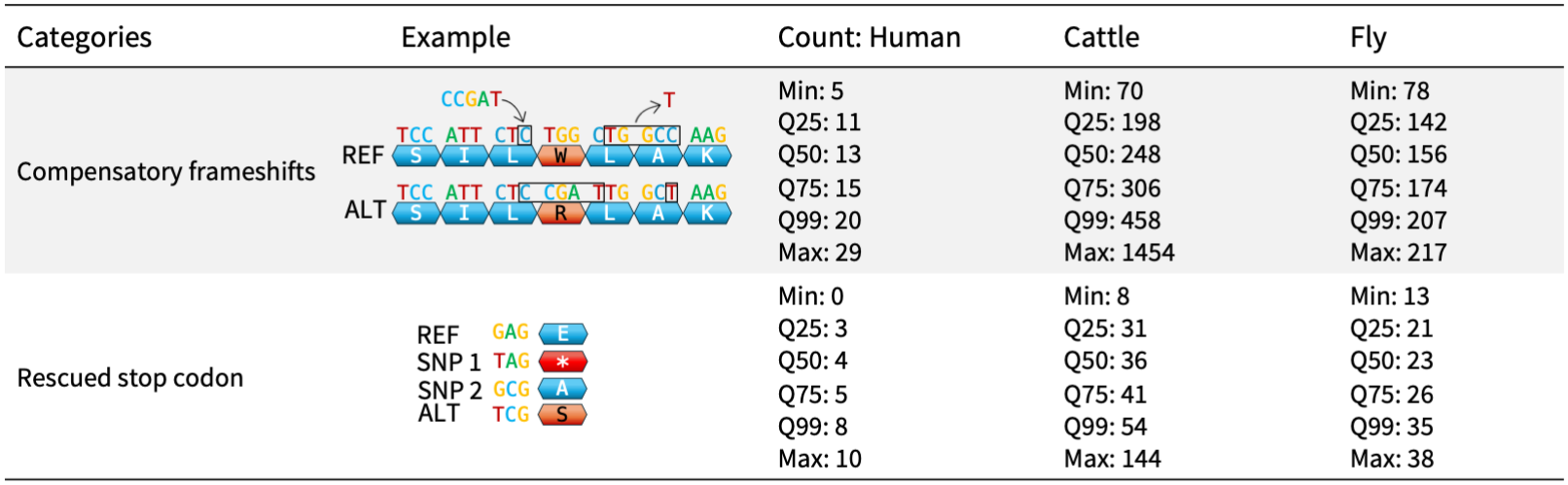
Compensatory effects annotated by BRAID. Within each species, compensatory effects in the two categories were counted in each individual (note that flies are inbred). The min, max, Q25, Q50, Q75, Q99, were the minimum, maximum, and 25%, 50%, 75%, and 99% quantile respectively of the counts within each population.

Second, we considered rescued stop codons where a premature stop codon mutation was rescued by another variant in the same codon. We identified a median number of 4, 36, 23 such rescue events in human, cattle, and fly respectively (Figure 3). This category of compensatory variation represented an otherwise falsely annotated LoF effect if variants were annotated independently.

### Distribution of loss-of-function variants across human populations

Identification of loss-of-function (LoF) variants is a significant challenge in variant annotation. The LoF identification procedure employed by gnomAD (LOFTEE) uses a rule-based filtering approach (Karczewski et al. 2020). For example, splice sites that are rescued by nearby in-frame splice sites are filtered. Premature stop codons near the end of the coding region (< 50bp) are also filtered. These filters share conceptual analogy with strategies implemented in BRAID. BRAID uses a more systematic approach by considering multiple variants on the same haplotypes and by aligning translated protein sequences to reference sequence and setting a tolerance threshold (default = 0.2) to define LoF genes.

To demonstrate the ability of BRAID to identify known LoF variants, we examined LoF haplotypes in the PCSK9 gene (Cohen et al. 2006), in which known nonsense variants (p.Tyr142Ter and p.Cys679Ter following gnomAD nomenclature) have been shown to affect plasma LDL cholesterol level and coronary heart disease. In the gnomAD database, p.Tyr142Ter is considered an LoF variant but p.Cys679Ter is a low confidence LoF because it is near the end of the coding sequence. BRAID found none of the 4,091 human individuals to contain an LoF PCSK9 gene because classifying a gene as LoF required all mRNA splice isoforms to be LoF. Nevertheless, when restricted to the primary transcript PCSK9-201, p.Tyr142Ter was present in 13 haplotypes and the mRNA was annotated as LoF while p.Cys679Ter was found in 16 haplotypes but the mRNA was not an LoF because the nonsense codon was near the end (Figure 4A).

**Figure 4.**
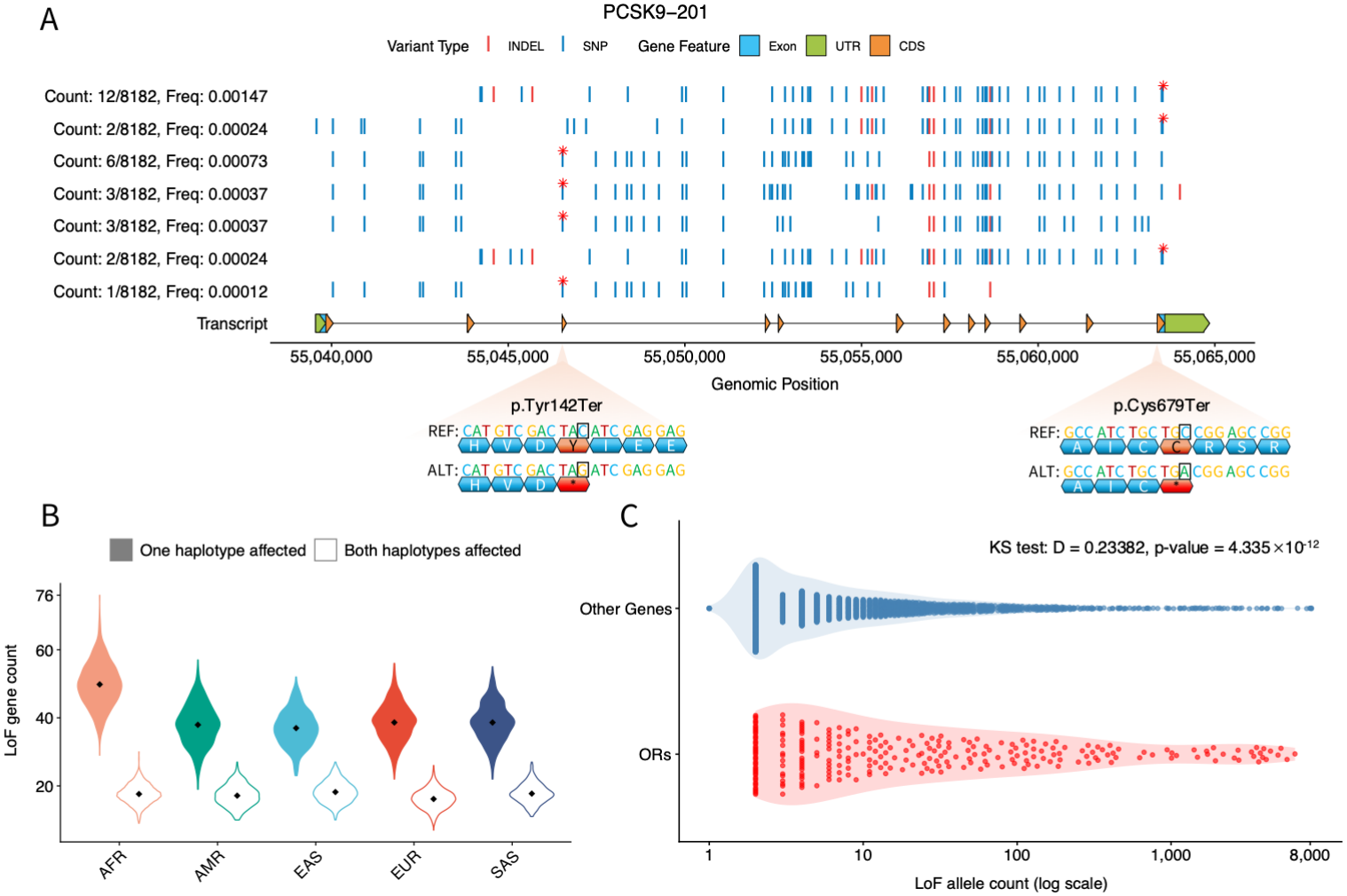
LoF gene identification in humans by BRAID. (A) annotation of haplotype effects by BRAID for transcript PCSK9-201 in the human dataset. (B) number of LoF genes in each human population. (C) LoF allele counts in olfactory receptor (ORs) and other genes. Distributional difference was tested by Kolmogorov–Smirnov (KS) test.

Furthermore, we compared results output by BRAID with those manually curated in the MacArthur et al. 2012 study for the individual NA12878 (MacArthur et al. 2012), which was also found in our human dataset. Several genes identified as LoF by MacArthur et al were also reported by BRAID as LoF, including TIGD6, CELA1, OR2T4, OR11G2, and OR4X1. Additionally, ACTN3, CYP4B1, SMPDL3B, MS4A14, and ZNF681 were LoF in MacArthur et al but not by BRAID because there were mRNA isoforms that were not affected by the LoF variants. Finally, no LoF haplotypes were detected by BRAID in FUT2, LCE1D, SPINK14, TUBA3E, KRTAP9-6, KRTAP9-7, and HTR3B because only missense variants or no variants were observed in our dataset. This discrepancy may be attributable to differences in variant filtering between the two datasets. The high concordance between previously reported LoF genes and our haplotype-based annotations indicates that BRAID can reliably detect and annotate functional variants in human genomes.

We then applied BRAID to the entire human dataset (Supplemental Table 1a) and examined the distribution of LoF genes among individuals across different populations. While individuals in all populations on average carried a similar number of genes where both haplotypes were affected by LoF, African (AFR) individuals carried the highest number of heterozygous LoF genes compared to East Asian (EAS), European (EUR), South Asian (SAS), and admixed American (AMR) individuals (Figure 4B). The frequency distribution of LoF genes was highly skewed. The vast majority of LoF genes were found in only a small number of individuals. Notably, olfactory receptors, the largest gene family in the human genome (Niimura and Nei 2003), were enriched for genes with a higher frequency of LoF haplotypes (Figure 4C, KS test P = 4.3 x 10^-12^). Other large gene families also showed similar pattern, including the keratin-associated protein (KRTAP) and the mucin gene families. The strong bias towards low frequency for LoF genes and the weakened bias for large gene families suggested widespread purifying selection as well as functional tolerance to LoF driven by redundancy and non-essentiality (Karczewski et al. 2020; Lek et al. 2016).

### LoF genes in the fly genome

We applied BRAID to the whole genome sequences of the 205 wild derived inbred lines of the *Drosophila melanogaster* Genetic Reference Panel (DGRP) (Huang et al. 2014). Because these lines were inbred by full sibling mating, each line represented a recombined haplotype from the wild. We identified a total of 2,099 LoF genes in the entire population, with each line carrying between 48 and 119 LoF genes (average = 92) (Figure 5A, Supplemental Table 1b). Similar to humans, large gene families including ORs, IRs, and GRs were enriched for LoF genes but with weaker high frequency bias (Figure 5B).

**Figure 5.**
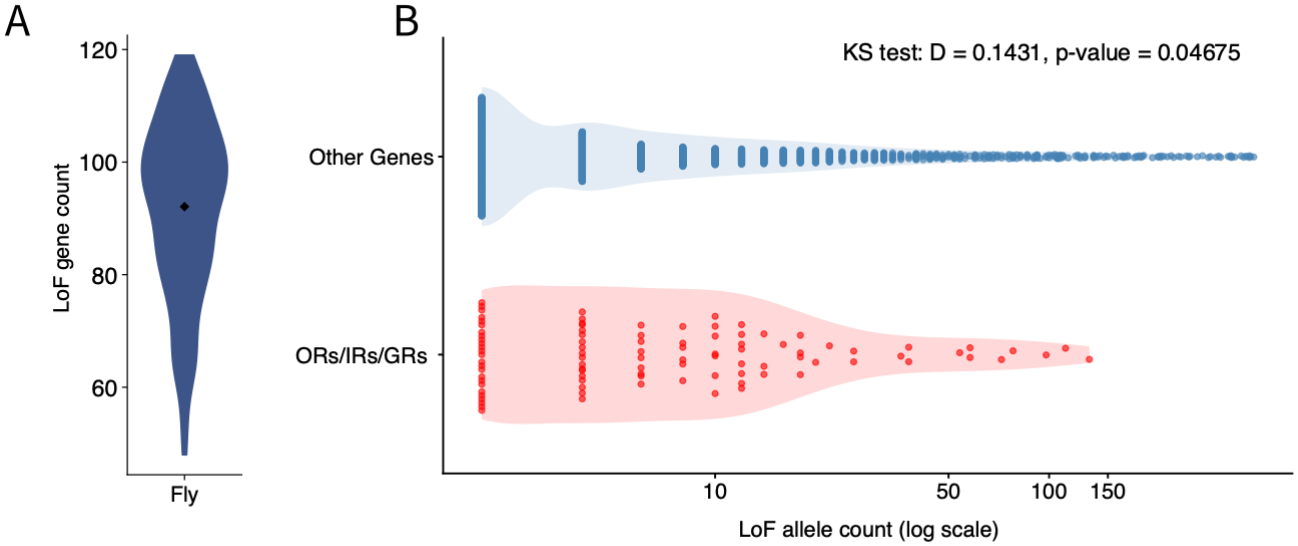
LoF gene identification in fruit flies by BRAID. (A) number of LoF genes in each inbred line of fruit flies (B) LoF allele counts in olfactory receptor (ORs), ionotropic receptor (IRs), gustatory receptor (GRs) and other genes. Distributional difference was tested by Kolmogorov–Smirnov (KS) test.

### LoF genes in world-wide cattle breeds

To further demonstrate the features of BRAID, we applied it to the phased variant call set of the 1000 Bull Genomes Project (Daetwyler et al. 2014). We identified 10,739 genes with LoF haplotypes across 4,109 bulls, including 3,928 bulls from 115 world-wide breeds and 181 bulls from crossbred or other groups. Within each bull, LoF genes affected one haplotype substantially more often than both haplotypes, consistent with the pattern observed in humans (Supplemental Table 1c). Overall, cattle genomes carried a larger number of LoF genes compared to humans and flies, suggesting that intense artificial selection for economic traits may have accumulated LoF genes (Figure 6A). There was substantial variation in LoF burden. A subset of the Angus breed exhibited excessive numbers of LoF genes, particularly for heterozygous LoF events (Figure 6B). The excess of LoF genes in these animals was unrelated to sequencing depth. Similar to humans, LoF genes were highly skewed towards low frequency and olfactory receptor genes were also enriched for higher frequency LoF genes (Figure 6C).

**Figure 6.**
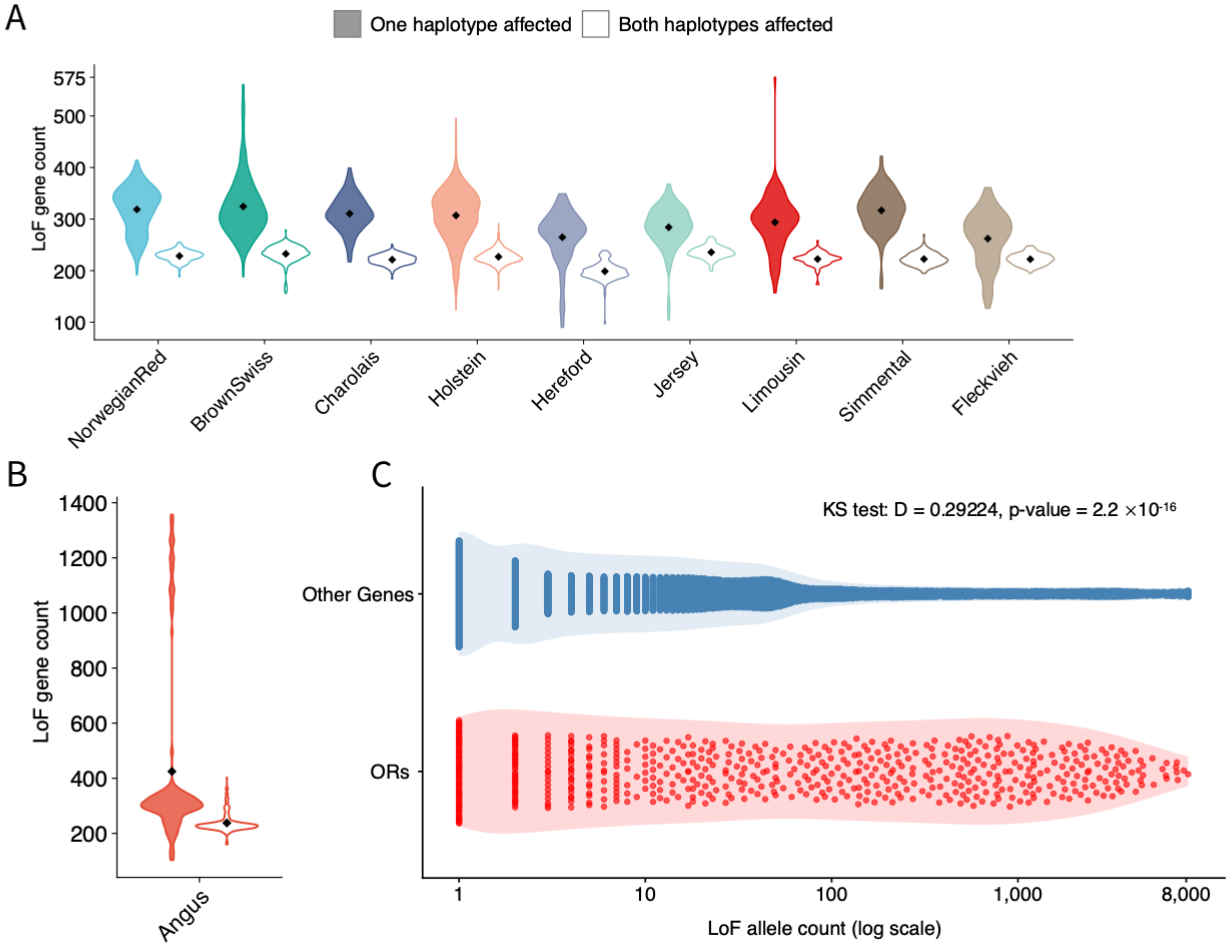
LoF gene identification in bulls by BRAID. (A) number of LoF genes in each bull separate by breed. (B) LoF gene counts in Angus breed. (C) LoF allele counts in olfactory receptor (Ors) and other genes Distributional difference was tested by Kolmogorov– Smirnov (KS) test.

Because the different breeds of cattle have diverged genetically and phenotypically during domestication and artificial selection for characteristic traits within each breed, we asked if the LoF haplotypes were shared or specific to each breed. Among the 10,739 genes that had at least one LoF haplotype in the cattle population, 581 were found in all six major breeds (n > 100) and 908 were specific to each of these breeds (Figure S1). Functional annotation revealed GO terms and pathways that were enriched in LoF genes found in each breed, many of which were related to immune responses (Supplemental Table 2a-f).

### LoF haplotypes associated with bull fertility

A subset of the 1000 bull genomes project individuals (43 Holsteins) were known to be subfertilie based on sire conception rate. Among these bulls, 852 LoF genes were found and no enrichment for GO terms or pathways was detected relative to LoF genes in the general Holstein population (Supplemental Table 2g). Nevertheless, several low-fertility-specific LoF genes identified in this study have previously been implicated in male reproductive function. For example, GSTP1 encodes a glutathione S-transferase involved in antioxidant defense, and polymorphisms in this gene have been associated with impaired semen quality and male infertility in multiple studies (Safarinejad et al. 2010). Furthermore, another low-fertility-specific LoF gene PRDX2 belongs to the peroxiredoxin family of antioxidant enzymes and has been reported to participate in protection against oxidative stress during spermatogenesis and sperm function (O’Flaherty 2014).

## Discussion

In this study, we developed a haplotype-based variant annotation software tool BRAID and applied it to systematically identify loss-of-function (LoF) genes across three species with population scale public whole genome sequence data, including human, cattle, and fruit fly. Unlike other existing annotation tools that evaluate variants independently and primarily focus on coding mutations, our framework incorporates phased haplotypes and enables the interpretation of combined effects from multiple coding and splice variants within the same haplotypes. Using this strategy, we identified cases in which combinations of variants jointly contributed to predicted functional loss or restoration. Such cases, common in populations, cannot be resolved using single-variant annotation approaches. We characterized two classes of compensatory events at the haplotype level, including restored reading frames caused by multiple frameshift variants and stop-loss rescue events. These results demonstrate that variant effects can differ substantially between single-variant and haplotype-aware interpretations, emphasizing the importance of haplotype-based annotation for accurate functional inference.

Comparative analyses across species and cattle breeds revealed substantial differences in the number and distribution of LoF genes. Nevertheless, olfactory receptor (OR) genes showed frequent LoF variation, consistent with previous observations that this gene family is subject to relatively relaxed selective constraints (Niimura and Nei 2003). In addition, immune- and sensory-related gene families exhibited elevated levels of LoF effects, suggesting increased functional redundancy or adaptive diversification within these loci. The majority of LoF variants were rare in the population, consistent with prevalent purifying selection against deleterious alleles.

In the subfertility Holstein bull sub, several candidate genes carrying LoF haplotypes, including GSTP1 and PRDX2, have previously been implicated in male fertility or sperm function. These findings suggest that the identified LoF variants may contribute to reduced male fertility and provide candidates for future functional validation.

An important prerequisite of BRAID is haplotype phasing of variants, whose accuracy affects annotation accuracy. In the studied datasets, they were either statistically phased (human and cattle) or genetically inbred (fly). Haplotype phasing is a well studied problem and can achieve very high accuracy (Browning et al. 2021; Delaneau et al. 2019; Loh et al. 2016). In addition, physical phasing is becoming common with long-read assemblies (Koren et al. 2018). Therefore, integrated annotation of DNA variants on haplotypes is increasingly important. BRAID offers a highly scalable approach to this problem.

## Methods

### Description of datasets

#### Human

Whole-genome haplotypes were obtained from the publicly available HGDP + 1000 Genomes dataset phased with SHAPEIT5 on GRCh38 (Koenig et al. 2024). This harmonized dataset features deep whole-genome sequencing data from the Human Genome Diversity Project (HGDP; mean = 34X, standard deviation = 6, range = 23-75X) and the 1000 Genomes Project (mean = 32X, standard deviation = 3, range = 26-66X). The analyzed cohort contains 153,894,851 variants from 4,091 unrelated individuals, representing seven continental ancestry groups (AFR, African; AMR, admixed American; CSA, Central/South Asian; EAS, East Asian; EUR, European; MID, Middle Eastern; and OCE, Oceanian).

#### Fly

Whole-genome genetic variation data for the Drosophila melanogaster Genetic Reference Panel (DGRP2) were obtained from the publicly available community resource comprising 205 fully sequenced inbred lines by 20 generations of full-sib mating derived from a single outbred population in Raleigh, North Carolina (Huang et al. 2014). These lines were sequenced to an average depth of 27X using Illumina GAII and HiSeq 2000 platforms. The final quality-filtered dataset yielded 4,853,802 single nucleotide polymorphisms (SNPs) and 1,296,080 non-SNP variants. The resultant variants represent a snapshot of standing genetic variation across the inbred lines, each of which is a haplotype.

#### Cattle

Whole-genome sequence variants were obtained from the 1000 Bull Genomes Project Run 8 reference panel based on ARS-UCD1.2 (Daetwyler et al. 2014). The dataset encompasses whole-genome sequencing data from 4,109 Bos taurus cattle, representing multiple dairy and beef breeds (e.g., Holstein, Angus, Hereford, Simmental, Fleckvieh and Jersey) capturing worldwide cattle diversity. Missing genotypes were subsequently imputed, and the dataset phased, utilizing Beagle as provided by the 1000 Bull Genomes Project (Browning et al. 2021). Within the dataset, a subset of 51 bulls were designated as subfertile, including 43 Holstein and 8 Jersey individuals. This subset was obtained in collaboration with Select Sires, Inc. (Plain City, OH) and was selected based on historical phenotype data of Sire Conception Rate (Norman et al. 2011), whereby these bulls had a SCR of ≤ -3, indicating that respective conception rates were three or more percentage points below the mean of the breed and deemed to be subfertile (Harstine et al. 2018).

### Haplotype-based DNA annotation by BRAID

BRAID requires three primary inputs: a reference genome in FASTA format, genome annotation in GFF3 or GTF format, and a phased VCF file.

For each transcript in the GFF3/GTF annotation, phased variants overlapping coding regions are extracted from the VCF file. GFF3/GTF annotations and reference FASTA sequences are parsed to define exon, CDS, intron, and splice-site structures. Variants are assigned to individual haplotypes according to phased genotype information. BRAID sequentially applies variant sequences to the reference coding sequence to generate two haplotype-specific CDS sequences for each diploid individual. Splice-disrupting variants are evaluated through exon skipping or intron retention events. BRAID then evaluates the functional impact of each reconstructed haplotype by comparing the translated protein sequence with the corresponding reference protein. Rather than relying solely on the annotation of individual variants, BRAID evaluates the cumulative effect of all phased variants present within a transcript. Results are summarized in tab-delimited output files containing haplotype-level mutation sets, altered transcript and protein sequences, predicted mutation categories, and sample-level haplotype allelic information. A coding transcript was considered LoF if the alternative protein sequence diverged from the reference protein sequence by more than 20% (adjustable option) of the total length. A coding gene was considered LoF if all transcripts were LoF. For comparison, annotations were also performed on the synthetic dataset using snpEff (v5.2) (Cingolani et al. 2012), and VEP-Haplosaurus (ensembl-vep release 113.0) (Spooner et al. 2018).

### GO and KEGG Enrichment Analysis

Functional enrichment analysis of LoF genes identified in cattle breed and in the low-fertility bull group was performed using DAVID (Sherman et al. 2026). Gene Ontology (GO) terms and Kyoto Encyclopedia of Genes and Genomes (KEGG) pathways were analyzed using the identified LoF genes as the target gene list. All genes that could be successfully annotated and evaluated by BRAID in the corresponding dataset were used as the background gene set. OR genes were excluded from the enrichment analyses. Terms with adjusted P values below 0.05 were considered significantly enriched.

## Data and code availability

All codes are in the GitHub repository (https://github.com/YuefanHuang1998/BRAID).

## Acknowledgement

The authors acknowledge support from the following sources: Select Sires, USDA-NIFA (Animal Breeding and Genetics RCN Student Fellowship), Michigan Alliance for Animal Agriculture (AA-18-008, AA-25-028), and NIH (R01GM138423).

