## Supplementary figures and images for "Annotating DNA variants on haplotypes"

### Supplemental Figure 1

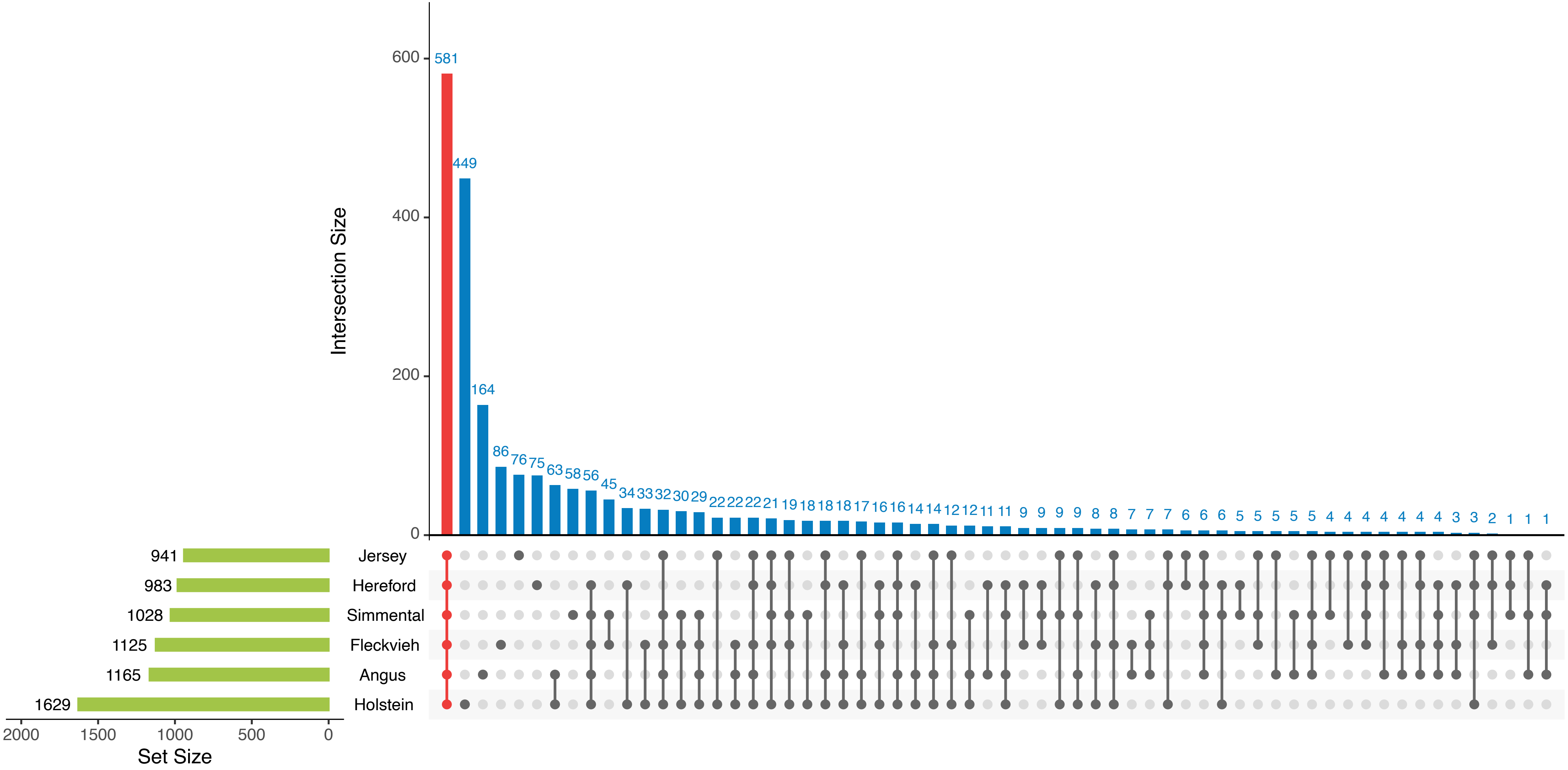

Intersection Size
600
400
200
0
581
449
164
86
76
75
63
58
56
45
34
33
32
30
29
22
22
22
21
19
18
18
18
17
16
16
14
14
12
12
11
11
9
9
9
9
8
8
7
7
7
6
6
6
5
5
5
5
5
4
4
4
4
4
4
4
3
3
2
1
1
1
941 Jersey
983 Hereford
1028 Simmental
1125 Fleckvieh
1165 Angus
1629 Holstein
2000
1500
1000
500
0
Set Size
